# From DMPs to DMRs: CMEnt, Characterization of Methylation through positional ENTanglement

**DOI:** 10.64898/2026.12.17.774797

**Authors:** Vasileios Lemonidis, Ken Op de Beeck, Joris Robert Vermeesch, Timon Vandamme, Guy Van Camp, Joe Ibrahim

## Abstract

**Motivation:** DNA methylation changes often affect neighboring CpGs. Regional analysis requires methods that can assemble independently selected differentially methylated positions (DMPs) while retaining links to their supporting evidence.

**Results:** We present **CMEnt** (Characterization of Methylation through positional Entanglement), an R/Bioconductor package that assembles differentially methylated regions (DMRs) from user-defined seeds using within-group methylation correlations. **CMEnt** supports methylation arrays and sequencing data, including disk-backed Oxford Nanopore Technologies (ONT) datasets. Simulations showed competitive recovery of injected DMRs, with the highest mean base-pair F1-score and intersection over union in the ONT benchmark. Applications to acute myeloid leukemia and pancreatic ductal adenocarcinoma demonstrated regional summarization and functional annotation of differential methylation. In a whole-genome ONT dataset, **CMEnt** assembled 61,187 DMRs from 6.57 million retained seeds in approximately three hours.

**Availability and implementation:** https://github.com/CMG-UA/CMEnt.

**Contact:** *Supplementary information:* Supplementary data are available online (DOI: 10.5281/zenodo.20592943).

## Introduction

DNA methylation is a major epigenetic mechanism involved in chromatin organization, transcriptional regulation and stable cell-state maintenance^1^. In disease, particularly cancer, aberrant methylation patterns are often not confined to isolated CpG loci but instead emerge as coordinated regional changes spanning multiple neighboring sites^2^. As a result, the identification of differentially methylated regions (DMRs) has become a central task in epigenome-wide association studies and cancer methylome analyses.

Most genome-scale methylation workflows begin with site-wise testing, yielding differentially methylated positions (DMPs), followed by a second stage in which local signals are aggregated into regions^3^. This regionalization step is important because single-CpG analyses may fail to capture broader, biologically coherent methylation alterations, whereas DMR-level inference can improve interpretability and statistical power. Existing DMR callers typically rely on one of several strategies, including smoothing probe-wise statistics, combining neighboring P-values, or defining adaptive local windows. In the microarray setting, widely used tools such as **Bumphunter**^4^, **DMRcate**^5^, **comb-p**^6^ and **ProbeLasso**^7^ exemplify these approaches and remain important standards in the field.

Despite their utility, existing methods require users to commit to specific assumptions regarding how regional methylation signals should be represented. Smoothing-based methods depend on bandwidth or kernel choices, P-value aggregation approaches depend on calibration of local dependence and thresholding, and window-based procedures may be sensitive to probe density, genomic context or annotation-dependent parameterization. These choices can substantially affect the size, resolution and ranking of reported regions. Moreover, many workflows already produce a biologically motivated set of significant DMPs upstream, yet available DMR callers do not always exploit such seed information in a direct and modular manner.

A further challenge is that methylation changes are spatially structured. Nearby CpGs often exhibit correlated behavior within biological groups, reflecting shared chromatin context and coordinated epigenetic regulation^8^. This local dependence suggests that regional methylation changes may be recoverable through connectivity relationships among neighboring loci, rather than exclusively through smoothing or fixed-window aggregation. A method that can explicitly exploit this structure while preserving flexibility in upstream differential testing would therefore be valuable, particularly for users who wish to decouple DMP detection from DMR construction.

Here we present **CMEnt**, an R package for the **C**haracterization of **M**ethylation through positional **Ent**anglement (source code available at https://github.com/CMG-UA/CMEnt). **CMEnt** separates the identification of differential methylation from the construction of its regional boundaries. User-supplied seeds provide the differential evidence, while within-group methylation connectivity determines how these sites are assembled and extended into regions. This modular design accommodates externally generated seed sets and multiple biological groups. Retaining seed identities and supporting-site membership also links regional assembly to subsequent analyses of sample discrimination and sequence context.

### Related Work

Genome-wide DNA methylation studies often start with single-CpG Epigenome-Wide Association Studies (EWAS), but clustering nearby CpGs into differentially methylated regions (DMRs) can substantially increase power ^9^. Many array- and sequencing-based methods have been developed to find regions of concerted methylation change. In general, tools either smooth or aggregate local signals or use adaptive windowing/segmentation. Published DMR callers typically smooth probe-level statistics or p-values across contiguous CpGs^9^. These include **Bumphunter**, **comb-p**, **DMRcate, DMRseq, hummingbird** and **ProbeLasso,** among others. Each has distinctive strengths: combining EWAS statistics improves detection but requires careful calibration^9^.

**Bumphunter** (Jaffe et al. ^4^) fits probe-level linear models across the genome. It groups probes within a user-defined distance, fits a regression at each probe, then smooths the estimated effect sizes across adjacent probes^4^. The statistical framework handles complex covariates and controls family-wise error via permutation; however, apart from being computationally intensive (due to bootstrapping), it is also sensitive to smoothing parameters. **Comb-p** (Pedersen et al.^6^) uses an autocorrelation-based reanalysis of probe p-values^6^. Given any set of EWAS p-values, it first estimates the spatial autocorrelation of methylation along the genome, then computes Stouffer–Liptak–Kechris (SLK) corrected p-values for each probe by combining neighboring p-values^6^. It then identifies peaks of low SLK p-values and defines DMRs by adjoining probes (e.g. within 200 bp) with enriched signals^6^. **DMRcate** (Peters et al.^5^) smooths probe-level statistics by applying a Gaussian-kernel smoother to EWAS z-scores (or t-statistics) of probes in a region^5^. The method sums the weighted squared statistics and computes a region p-value^5^. **DMRseq** (Korthauer et al.^10^) is a method for identifying differentially methylated regions from bisulfite sequencing data, designed to provide region-level inference while accounting for the genome-wide search process, by scanning the genome for spatially coherent methylation differences and assigning region-level test statistics against a pooled permutation-based null distribution^10^. **Hummingbird** (Ji ^11^) is a method developed to detect DMRs from whole-genome or reduced-representation bisulfite sequencing data. Its main methodological feature is the use of a Bayesian hidden Markov model to represent the spatial dependence of methylation states along each chromosome ^11^. An alternative strategy is based on adaptive-window operations, an example being **ProbeLasso** (Butcher et al.^7^). ProbeLasso (implemented in the **ChAMP** suite^12^) adjusts for the non-uniform spacing of Infinium probes by tailoring “lasso” windows to gene and CpG island context^7^. In brief, probes are stratified by annotation (e.g. gene body vs. promoter, CpG island vs. shore), and empirical quantile-based radii are computed to reflect local probe density. Any overlapping windows capturing a minimum number of significant probes are merged to form a DMR^7^.

In summary, most DMR callers aggregate probe-level evidence via smoothing or p-value combination. Their performance varies: none dominates under all settings, and Mallik *et al.* reported that *precision* is generally high but *power* can be low for small-effect DMRs, whereas **comb-p** shows notably higher sensitivity^13^. Each method’s choice of parameters and significance testing (bootstrapping, FDR or Sidák corrections, etc.) affects its false positive control and resolution. We present a complementary approach that allows users to select an initial set of differentially methylated seeds and operates directly on the samples’ methylation values. A conceptually related approach is **A-clustering**, which identifies clusters of adjacent CpG sites according to methylation correlation and subsequently tests these clusters for exposure association using generalized estimating equations^14^. Our method differs from this strategy in the order and role of differential evidence. Rather than first defining phenotype-independent co-methylated domains, **CMEnt** starts from user-defined seed loci, typically significant DMPs, and uses within-group local methylation connectivity to assemble and extend DMRs around these seeds.

## Materials and Methods

### Algorithm

The developed DMR assembly algorithm is a multi-step, bottom-up approach. Its two main stages are visually summarized in **Figure 1** and detailed in Supplementary 1. Positional entanglement, defined as statistically significant within-group methylation correlations between nearby positions, is leveraged to form regions that follow similar methylation changes across individuals belonging to the same studied group. We approach differential methylation by allowing these entangled regions to be guided by a predefined set of significantly differentially methylated sites. In other words, we model the DMR analysis using orthogonal decomposition, using non-spatial, differential methylation analysis to guide spatial, non-differential methylation assembly. This DMR assembly strategy enables a coherent transition from DMP-level signals to regional methylation patterns, while the seed information can be retained for downstream motif-enrichment and sequence-based DMR interaction analyses (Supplementary 1.4).

**Figure 1.**
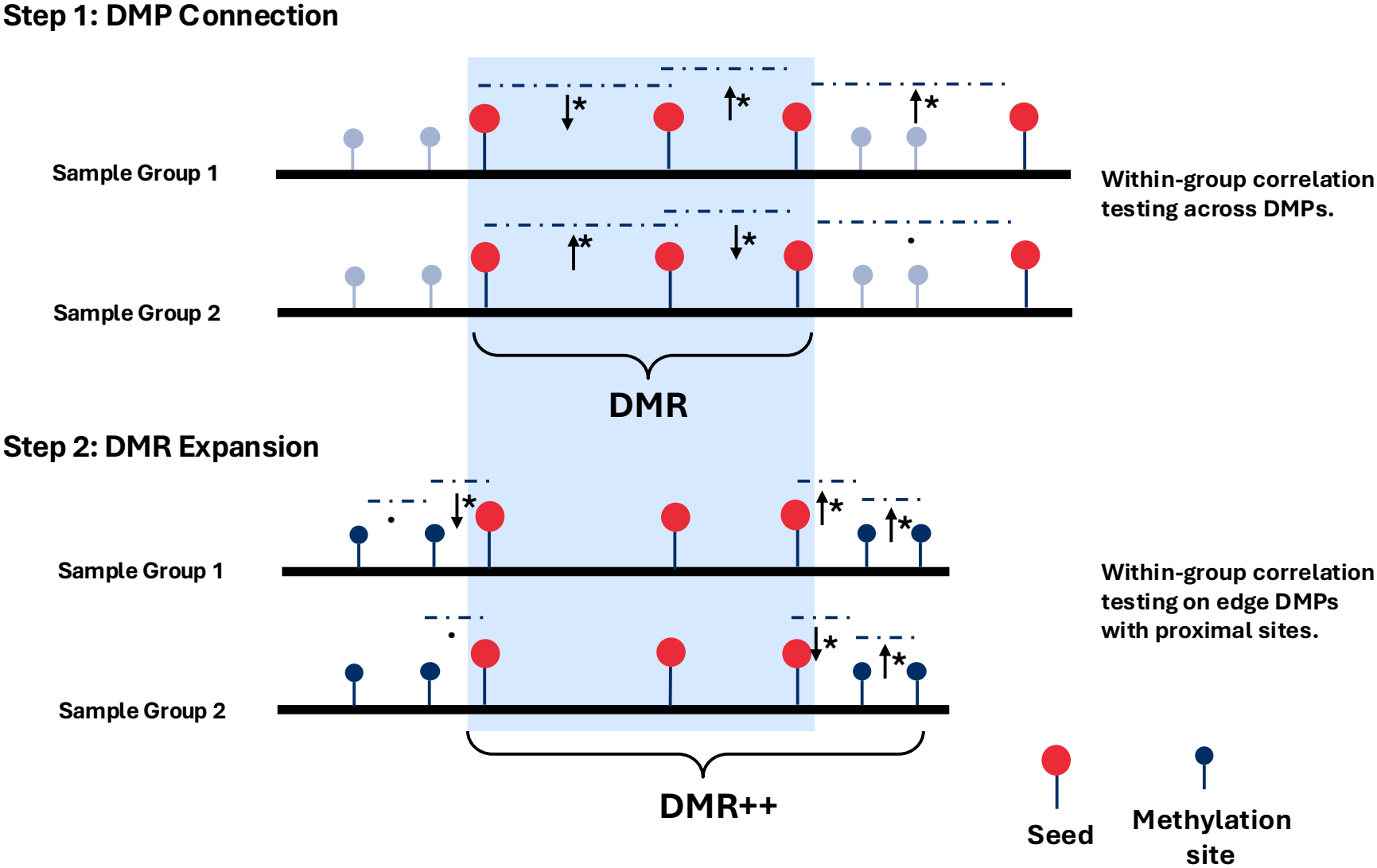
First two steps of DMR formation, based on positional entanglement. Arrows with an asterisk represent significant within-group correlation relationships.

#### Biological groups and covariate adjustment

**CMEnt** distinguishes the biological groups used to assess connectivity from the binary case-control labels used for effect-size summaries and discriminative ranking. For example, several disease subtypes can retain separate group identities during connectivity estimation while sharing the same case label. Depending on the selected entanglement rule, weak or strong, connectivity requires support from at least one group or across all assessed groups. When covariates are supplied, site-specific M-values are regressed on these covariates separately within each group, and correlations are calculated between the residuals. For estimable parametric correlations, the residual degrees of freedom are calculated as *n* − *rank*(*X*) − 1, where X is the within-group covariate design matrix including its intercept.

#### Boundary construction and traceability

Region construction proceeds through seed assembly and subsequent extension to surrounding methylation sites. Separate gap allowances control bridging during these stages, while genomic distance limits restrict the connections considered. During extension, an optional absolute methylation-difference threshold can support inclusion independently of the correlation criterion. Bridged gaps can increase the genomic extent of a region without contributing additional supporting sites. Overlapping regions are subsequently merged and filtered according to the specified support requirements. The output retains supporting seed and site identities, extension information and stopping reasons, allowing the reported boundaries to be traced to the underlying assembly decisions.

#### Discriminative ranking and DMB formation

To prioritize and rank called DMRs, a support vector machine (SVM) approach has been developed to score each DMR using methylation values at the supporting sites in a five-fold cross-validation setting (Supplementary 1.2). Scores were observed to vary gradually across neighboring DMRs, and this phenomenon of increasing scores, a plateau and decreasing scores is further used to identify differentially methylated blocks (DMBs), spanning large genomic regions (Supplementary 1.3).

#### Computational implementation

To accommodate sequencing-scale datasets, **CMEnt** can restrict extension-stage connectivity calculations to genomic windows surrounding seed-derived candidate regions. Whole-genome connectivity remains available when this restriction is disabled. Methylation values are accessed through a common interface supporting in-memory matrices, indexed files and disk-backed sequencing objects. Chunked processing and bounded materialization limit the amount of data simultaneously loaded, while chromosome-level parallelism distributes independent calculations. Window size is therefore both a computational parameter and a constraint on the genomic extent available for extension; the settings used in each experiment are reported in Supplementary 2.

### Software

**CMEnt** was implemented as an R/Bioconductor package for the identification and characterization of DMRs from genomic seed loci, typically DMPs, using R >= 4.6.0. The package accepts methylation beta values as in-memory matrices, tabular beta-value files, *tabix*-indexed *BED*-like files, *bsseq*-compatible objects, or custom methylation *BED* files, enabling use with Illumina 27K, 450K, EPIC, EPICv2, mouse methylation arrays, and sequencing-based methylation datasets. **CMEnt** does not impose a specific upstream differential methylation workflow: seed loci can be generated externally, while helper functions (findDMPsArray, findDMPsBSSeq) are available for array- and BS-seq-based DMP calling.

The core **CMEnt** workflow (buildDMRs) starts from seed loci and methylation beta values, then constructs DMRs through a positional entanglement procedure (Supplementary 1.1). First, nearby seeds are connected according to methylation-profile correlation across samples, using either weak or strong group-wise connectivity rules. Second, preliminary regions are expanded to neighboring methylation sites when local correlation evidence or a user-defined effect-size criterion supports inclusion. Third, overlapping or adjacent candidate regions are merged and filtered according to the number of supporting seeds and methylation sites. When seed-level p-values are available, **CMEnt** computes seed-level combined evidence scores using Stouffer’s method and applies global FDR correction. Optional covariate adjustment is supported by computing correlations on residualized methylation values.

**CMEnt** also provides downstream characterization modules. DMRs can be annotated with overlapping genes (annotateDMRsWithGenes), scored using cross-validated support vector machine classification as a complementary measure of sample-level discriminative power (scoreDMRs), and queried for sequence motifs using genome annotations and JASPAR resources (extractDMRMotifs). Motif similarity between DMRs can be used to infer motif-based DMR interaction networks and connected components (computeDMRsInteraction). Visualization functions include single-region methylation plots (plotDMR), multi-region summaries (plotDMRs), Manhattan-style DMR score plots (plotDMRsManhattan), circos plots (plotDMRsCircos), and an interactive Shiny viewer for browsing **CMEnt** outputs (launchCMEntViewer). The implementation relies on standard R and Bioconductor infrastructure, including **GenomicRanges**^15^, **IRanges**^15^, **BiocParallel**^16^, **data.table**^17^, **bsseq**^18^, **bedr**^19^, **HDF5Array**^20^, **Biostrings**^21^, **BSgenome**^22^, **TFBSTools**^23^, **JASPAR2024**^24^, **ggplot2**^25^, **ComplexHeatmap**^26^, **circlize**^27^, **plotly**^28^, **shiny**^29^, and **e1071**^30^. A Docker image (available at ghcr.io/cmg-ua/cment/) is provided to support reproducible execution with pre-installed dependencies and command-line access to the **CMEnt** workflow.

### Performance assessment

To assess **CMEnt**’s performance, we evaluated it in two simulated scenarios and three real-world case studies. Simulation details are provided in Supplementary 1.5. The runtime was assessed using a Google Batch task on a c2d-highmem-8 VM, running Ubuntu 24.04, with an AMD EPYC 7B13 processor at 2.32 GHz and 52 GB RAM. All tools were run in parallel mode, where supported, with **BiocParallel** configuration set to 8 cores. Further execution details are provided in Supplementary 2. The performance was assessed both at a macro (regional) and micro (bp) level. For the macro level, we used a stringent definition for correctly called regions, as those that overlapped with exactly one ground truth region.

#### Benchmarks

##### B-450K

The first simulation, termed B-450K, is based on a dataset of 656 healthy controls, found in Gene Expression Omnibus (GEO) series GSE40279 (Supplementary 2.1). Quantile normalization was applied to a random subset of 100 samples and chromosomes 20 and 21 were extracted. After residualizing methylation values on age and gender covariates, the **CMEnt** function simulateDMRs (Supplementary 1.5) was used to inject 500 artificial DMRs into the dataset, resulting in 50 controls and 50 cases. Then, DMPs were identified using **limma** with Bayesian shrinkage (*eBayes*) and the *topTable* function. Using the ground truth, we assessed the tool’s performance against four other methods: **Bumphunter**, **DMRcate**, **comb-p** and **ProbeLasso.** The procedure was repeated ten times, with simulation parameters sampled for each run from the following ranges: seed: [0,1000]; delta_beta_max: [0.2, 0.5] and expected_corr: [0.3, 0.7].

##### B-ONT

The second simulation, termed B-ONT, is a benchmarking simulation study based on 5 ONT samples from healthy neuroendocrine islets (Supplementary 2.2). Basecalling of the *POD5* files was performed using **Dorado** (v1.2.0) “hac 5mCG_5hmCG” model, followed by alignment with **Dorado** and **modkit** (v0.5.1rc1_u16) pileup, retaining the “m” modification, and returning bedMethyl files. **RBedMethyl**^31^ was used to merge the samples into a single *HDF5* dataset, retain chromosomes 20 and 21, apply a minimum coverage threshold of 10 reads, and convert the data to a *BSseq* object. The product was supplied to **CMEnt**’s augmentBSSeq function (Supplementary 1.6), with min_samples:3, which generated 15 additional samples, yielding 20 control samples in total. 1000 DMRs were spiked in using **CMEnt**’s simulateDMRs function (Supplementary 1.5), producing 10 controls and 10 cases. DMPs were identified with the **DSS** package^32^ and sites with an FDR-adjusted p-value below 0.05 were selected as seeds for **CMEnt**. The ground truth was used to assess the tool versus **DMRcate**, **DMRseq, DSS** and **hummingbird**. We retained exactly the same simulation scheme (10 iterations) and parameter selection as in B-450K.

#### Case Studies

##### S-450K

The first case study, termed S-450K, was based on a HumanMethylation450 dataset available under GEO accession GSE63409, comprising an acute myeloid leukemia (AML) cohort of 15 patients, represented by 44 leukemia stem and blast cell samples, and 30 normal hematopoietic stem and progenitor cell controls from healthy bone marrow ^33^. All samples passed quality control. Functional normalization and probe filtering were then applied, including a detection p-value threshold of 0.01, SNP filtering with **minfi**’s dropLociWithSnps function ^34^, and removal of cross-reactive, non-specific and Bowtie2 multi-mapped probes ^35^. Patient ID, predicted sex and cell type were used as covariates during DMP detection with **limma**^36^, using eBayes and topTable (Supplementary 2.3).

##### S-EPIC

The second case study, termed S-EPIC, was based on GEO accession GSE244696, a pancreatic ductal adenocarcinoma (PDAC) Microarray EPIC study comparing tumor-cell-enriched and stroma-cell-enriched compartments ^37^. The GEO deposition includes 13 matched stroma-tumor sample pairs. We applied preprocessing similar to that used for S-450K, but with lists of probes corresponding to the EPIC platform ^35^ (Supplementary 2.4). The authors of the original publication provide both a selection of 25,410 DMPs, which were supplied as seeds to **CMEnt**, and 29 DMRs reported by **Bumphunter**, which were compared to the output of **CMEnt**^37^. Predicted sex was considered as a covariate during this comparison.

On the same dataset, **CMEnt**’s assembly ability was also assessed by independently permuting intact locus-level methylation profiles among measured loci within each chromosome, preserving the phenotype, sample structure, locus-profile distribution, seed count, and exact seed geometry, while disrupting the alignment between genomic proximity and methylation-profile similarity. The Monte Carlo p-value quantified how often the number of the supporting seeds within the assembled DMRs was at least as large as the number integrated in DMRs without permutation (*N*_0_):

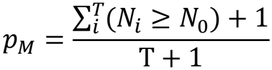

The analysis used T = 999 permutations of the original dataset. Covariate adjustment was omitted from both the observed and permuted analyses to reduce computation time.

##### S-ONT

The final case study, S-ONT, used an in-house Oxford Nanopore Technologies (ONT) dataset of 15 pancreatic neuroendocrine tumor (PNET) samples and 5 independent commercially acquired neuroendocrine islet samples. Samples were sequenced with PromethION 24, one sample per flow cell, with R10.4.1 pore chemistry. DNA input ranged from 1,900 to 4,400 ng. Basecalling and alignment were performed with **Dorado** v2.1.0, using the “hac 5mCG_5hmCG” basecalling model. The median sequence coverage was 38x for the islet samples and 18x for the tumor samples. **modkit** *pileup* was applied on the produced BAM files, followed by the application of **RBedMethyl** to retain the specified modification calls and sites with at least 10x coverage within autosomal chromosomes. DMPs were identified using **DSS** and selected at an FDR threshold of 0.05. Before regional assembly, seed loci were sparsified using **CMEnt**’s sparsifySeeds function with min_distance = 50 bp.

## Results

### Benchmarks

F1-score, defined by 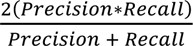, and the intersection over union (IoU), defined by 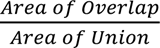, were the primary metrics used to assess the methods’ performance within each benchmark. F1-score summarizes the balance between precision and recall, whereas IoU provides a stricter assessment of base-pair-level agreement between the called and simulated DMR intervals. The *BSseq* objects used in the benchmarks were disk-backed in *HDF5* format.

#### B-450K

In the B-450K simulation, **CMEnt** recovered a regional landscape that closely matched the injected ground truth not only in detection performance, but also in the geometry of the called regions. Across the ten simulation runs, the number of **CMEnt** DMRs was almost identical to the 500 simulated regions across simulations, with a mean of 497 reported DMRs, a median width of 862 bp compared with 919 bp in the ground truth, and a total coverage of 447.8 kb compared with 478.3 kb for the ground truth (**Table 1**). **comb-p** returned a comparable number of regions to the ground truth, whereas the rest of the methods assessed had reduced performance.

**Table 1.** B-450K DMR summary statistics by method, and the total runtime required to run each tool (bp: base pairs, kb: kilo bases). The mean and standard deviation are reported for each statistic. The runtime and heap were estimated on a Google Batch task c2d-highmem-8 VM instance, with 52 GB available RAM, in 8 parallel jobs.

| **Method** | **Number of DMRs** | **Median width (bp)** | **Min width (bp)** | **Max width (bp)** | **Total Coverage (kb)** | **Runtime (sec)** |
|---|---|---|---|---|---|---|
| **Bumphunter** | 366 (+/- 44) | 748 (+/- 66) | 95 (+/- 22) | 1874 (+/- 100) | 291.5 (+/- 58.1) | **6.3 (+/- 0.4)** |
| **CMEnt** | 497 (+/- 10) | 862 (+/- 35) | 78 (+/- 34) | 1963 (+/- 10) | 447.8 (+/- 20.4) | 12.1 (+/- 1.4) |
| **comb-p** | 483 (+/- 29) | 930 (+/- 23) | 121 (+/- 13) | 1970 (+/- 4) | 467.9 (+/- 20.3) | 8.2 (+/- 1.8) |
| **DMRcate** | 413 (+/- 59) | 1147 (+/- 97) | 155 (+/- 35) | 4430 (+/- 965) | 505.4 (+/- 108.8) | 6.8 (+/- 5.5) |
| **ProbeLasso** | 76 (+/- 7) | 896 (+/- 51) | 66 (+/- 23) | 12848 (+/- 2936) | 176.1 (+/- 33.7) | 30.3 (+/- 0.2) |
| **Ground Truth** | 500 (+/- 0) | 919 (+/- 9) | 118 (+/- 13) | 1969 (+/- 4) | 478.3 (+/- 3.6) |  |

The distinction between DMR-level and base-pair-level performance further clarifies the behavior of the methods. At the macro level, several tools showed perfect or near-perfect precision, indicating that most called regions overlapped true DMRs (**Table 2**). However, this high precision often came at the cost of reduced recall. **Bumphunter**, **DMRcate** and **ProbeLasso** missed a mean of 134, 74 and 421 simulated DMRs, respectively, whereas **CMEnt** missed only 7 (**Table 2**). At the micro level, where boundary agreement is evaluated directly, **CMEnt** achieved a base-pair F1-score of 96% and an IoU of 93%, respectively, indicating good concordance with the true genomic extent of the simulated regions, whereas **comb-p** achieved the highest mean base-pair F1-score and IoU (**Table 2**).

**Table 2.** B-450K methods DMR detection performance. True/False positives (TP/FP), precision, recall and F1-score are reported at the macro-level, namely when DMR hits overlap with one or more ground truth DMRs, by at least 1 bp. Many-to-one and one-to-many overlaps (predicted-to-actual) are possible, and those are considered false positives when computing macro metrics. At the micro-level, i.e., when the findings are compared at a base-pair resolution with the ground truth, precision, recall, F1-score, and intersection-over-union (IoU) metrics are reported. The mean and standard deviation are reported for each metric.

| **Method** | **one-to-one overlaps (TP)** | **one-to-many overlaps** | **many-to-one overlaps** | **FP** | **Macro (DMR level)** |  |  | **Micro (bp level)** |  |  |  |
|  |  |  |  |  | **Precision** | **Recall** | **F1** | **Precision** | **Recall** | **F1** | **IoU** |
|---|---|---|---|---|---|---|---|---|---|---|---|
| **Bumphunter** | 366 (+/- 43) | **0 (+/- 0)** | 1 (+/- 1) | **0 (+/- 0)** | **1.00 (+/- 0.00)** | 0.73 (+/- 0.09) | 0.84 (+/- 0.06) | **1.00 (+/- 0.00)** | 0.61 (+/- 0.12) | 0.75 (+/- 0.09) | 0.61 (+/- 0.12) |
| **CMEnt** | **493 (+/- 9)** | **0 (+/- 0)** | 1 (+/- 2) | 3 (+/- 1) | 0.99 (+/- 0.00) | **0.99 (+/- 0.02)** | **0.99 (+/- 0.01)** | **1.00 (+/- 0.00)** | 0.93 (+/- 0.04) | 0.96 (+/- 0.02) | 0.93 (+/- 0.04) |
| **comb-p** | 483 (+/- 29) | **0 (+/- 0)** | **0 (+/- 0)** | **0 (+/- 0)** | **1.00 (+/- 0.00)** | 0.97 (+/- 0.06) | 0.98 (+/- 0.03) | **1.00 (+/- 0.00)** | **0.98 (+/- 0.04)** | **0.99 (+/- 0.02)** | **0.97 (+/- 0.04)** |
| **DMRcate** | 401 (+/- 56) | 12 (+/- 4) | **0 (+/- 0)** | **0 (+/- 0)** | 0.97 (+/- 0.01) | 0.80 (+/- 0.11) | 0.87 (+/- 0.07) | 0.81 (+/- 0.06) | 0.84 (+/- 0.13) | 0.82 (+/- 0.04) | 0.69 (+/- 0.06) |
| **ProbeLasso** | 73 (+/- 6) | 3 (+/- 1) | **0 (+/- 0)** | **0 (+/- 0)** | 0.96 (+/- 0.01) | 0.15 (+/- 0.01) | 0.25 (+/- 0.02) | 0.25 (+/- 0.03) | 0.09 (+/- 0.01) | 0.13 (+/- 0.01) | 0.07 (+/- 0.01) |

#### B-ONT

In the B-ONT benchmark, the performance gap became more pronounced. **CMEnt** again produced a number of regions close to the ground truth, with a simulation-wide mean of 968 DMRs compared with 1000 simulated DMRs, and a mean of the per-run median widths of 3764 bp compared with 3509 bp (**Table 3**). By contrast, **DMRcate**, **dmrseq, DSS** and **hummingbird** reported fewer regions and covered less of the simulated methylation landscape. This under-representation was reflected in the detection metrics: although the alternative methods maintained very high precision, their recall was markedly reduced, especially for **DMRcate** and **hummingbird**. **CMEnt** recorded the highest mean micro-F1 score of 88% and an IoU of 78%, with similar metrics for **dmrseq** (**Table 4**). **DSS** took a mean of 65 seconds to compute the seeds to be supplied to **CMEnt**. **dmrseq** required approximately 39 times the total runtime and approximately 2.4 times the maximum R memory heap to compute the results than **CMEnt**, with seed computation included (**Table 3**).

**Table 3.**
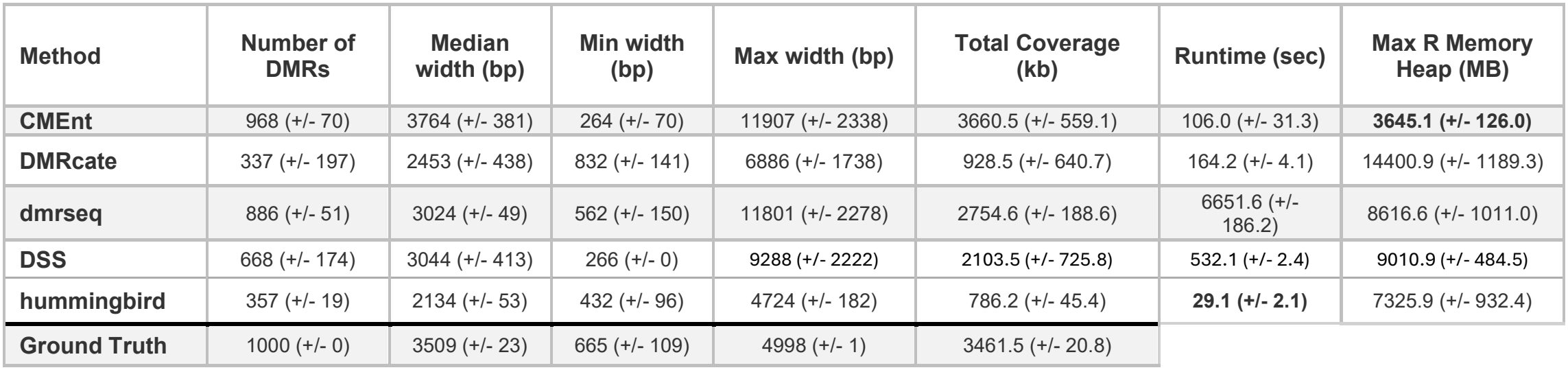
B-ONT DMR summary statistics by method, the total runtime and max R memory heap recorded for each tool (bp: base pairs, kb: kilo bases, MB: Megabytes). The runtime and heap were estimated on a Google Batch task c2d-highmem-8 VM instance, with 52 GB available RAM, in 8 parallel jobs.

| **Method** | **Number of DMRs** | **Median width (bp)** | **Min width (bp)** | **Max width (bp)** | **Total Coverage (kb)** | **Runtime (sec)** | **Max R Memory Heap (MB)** |
|---|---|---|---|---|---|---|---|
| **CMEnt** | 968 (+/- 70) | 3764 (+/- 381) | 264 (+/- 70) | 11907 (+/- 2338) | 3660.5 (+/- 559.1) | 106.0 (+/- 31.3) | **3645.1 (+/- 126.0)** |
| **DMRcate** | 337 (+/- 197) | 2453 (+/- 438) | 832 (+/- 141) | 6886 (+/- 1738) | 928.5 (+/- 640.7) | 164.2 (+/- 4.1) | 14400.9 (+/- 1189.3) |
| **dmrseq** | 886 (+/- 51) | 3024 (+/- 49) | 562 (+/- 150) | 11801 (+/- 2278) | 2754.6 (+/- 188.6) | 6651.6 (+/- 186.2) | 8616.6 (+/- 1011.0) |
| **DSS** | 668 (+/- 174) | 3044 (+/- 413) | 266 (+/- 0) | 9288 (+/- 2222) | 2103.5 (+/- 725.8) | 532.1 (+/- 2.4) | 9010.9 (+/- 484.5) |
| **hummingbird** | 357 (+/- 19) | 2134 (+/- 53) | 432 (+/- 96) | 4724 (+/- 182) | 786.2 (+/- 45.4) | **29.1 (+/- 2.1)** | 7325.9 (+/- 932.4) |
| **Ground Truth** | 1000 (+/- 0) | 3509 (+/- 23) | 665 (+/- 109) | 4998 (+/- 1) | 3461.5 (+/- 20.8) |  |  |

**Table 4.** B-ONT methods DMR detection performance. True/False positives (TP/FP), precision, recall and F1-score are reported at the macro-level, namely when DMR hits overlap with one or more ground truth DMRs, by at least 1 bp. Many-to-one and one-to-many (predicted-to-actual) overlaps are possible, and those are considered false positives when computing macro metrics. At the micro-level, i.e., when the findings are compared at a base-pair resolution with the ground truth, precision, recall, F1-score, and intersection-over-union (IoU) metrics are reported. The mean and standard deviation are reported for each metric.

| **Method** | **one-to-one overlaps (TP)** | **one-to-many overlaps** | **many-to-one overlaps** | **FP** | **Macro (DMR level)** |  |  | **Micro (bp level)** |  |  |  |
|  |  |  |  |  | **Precision** | **Recall** | **F1** | **Precision** | **Recall** | **F1** | **IoU** |
|---|---|---|---|---|---|---|---|---|---|---|---|
| **CMEnt** | **860 (+/- 89)** | 35 (+/- 10) | 62 (+/- 44) | 10 (+/- 7) | 0.89 (+/- 0.04) | 0.86 (+/- 0.09) | 0.87 (+/- 0.06) | 0.86 (+/- 0.02) | **0.91 (+/- 0.13)** | **0.88 (+/- 0.06)** | **0.78 (+/- 0.09)** |
| **DMRcate** | 330 (+/- 191) | 6 (+/- 7) | **0 (+/- 0)** | **0 (+/- 0)** | **0.99 (+/- 0.01)** | 0.33 (+/- 0.19) | 0.46 (+/- 0.23) | 0.99 (+/- 0.00) | 0.27 (+/- 0.18) | 0.39 (+/- 0.23) | 0.27 (+/- 0.18) |
| **dmrseq** | 854 (+/- 46) | 32 (+/- 8) | **0 (+/- 0)** | **0 (+/- 0)** | 0.96 (+/- 0.01) | 0.85 (+/- 0.05) | **0.91 (+/- 0.03)** | 0.98 (+/- 0.00) | 0.78 (+/- 0.05) | 0.87 (+/- 0.03) | 0.77 (+/- 0.05) |
| **DSS** | 641 (+/- 167) | 16 (+/- 11) | 5 (+/- 3) | 5 (+/- 1) | 0.96 (+/- 0.01) | 0.64 (+/- 0.17) | 0.76 (+/- 0.14) | 0.99 (+/- 0.00) | 0.60 (+/- 0.21) | 0.73 (+/- 0.19) | 0.60 (+/- 0.21) |
| **hummingbird** | 348 (+/- 16) | **0 (+/- 0)** | 9 (+/- 3) | **0 (+/- 0)** | 0.98 (+/- 0.01) | 0.35 (+/- 0.02) | 0.51 (+/- 0.02) | **1.00 (+/- 0.00)** | 0.23 (+/- 0.01) | 0.37 (+/- 0.02) | 0.23 (+/- 0.01) |

### Case Studies

#### S-450K

Applying **CMEnt** to the AML dataset^38^, using 72,556 significant DMPs (FDR<0.05 and |Δβ|≥0.05) as seeds, returned 8654 DMRs in less than 6 minutes. Out of these, 5034 were found to be hypermethylated and 3620 hypomethylated. 13.1% of the reported DMRs did not overlap an annotated gene (**Figure 2A**). **CMEnt** preferentially selected CpG-rich regions, compared to the significant DMPs identified (**Figure 2B**). The top-scoring DMR overlapped the promoter and gene body of CD247 and achieved a five-fold cross-validation accuracy of 82% (**Figure 2C**). Through assessing the DMR interaction, several connected components were identified, out of which the produced PWMs had high similarity (>0.85) with the PWMs of the binding domains of KLF15, KLF7, VEZF1, SP2, Ahr::Arnt and ARNT::HIF1A transcription factors (**Figure 2D**).

**Figure 2.**
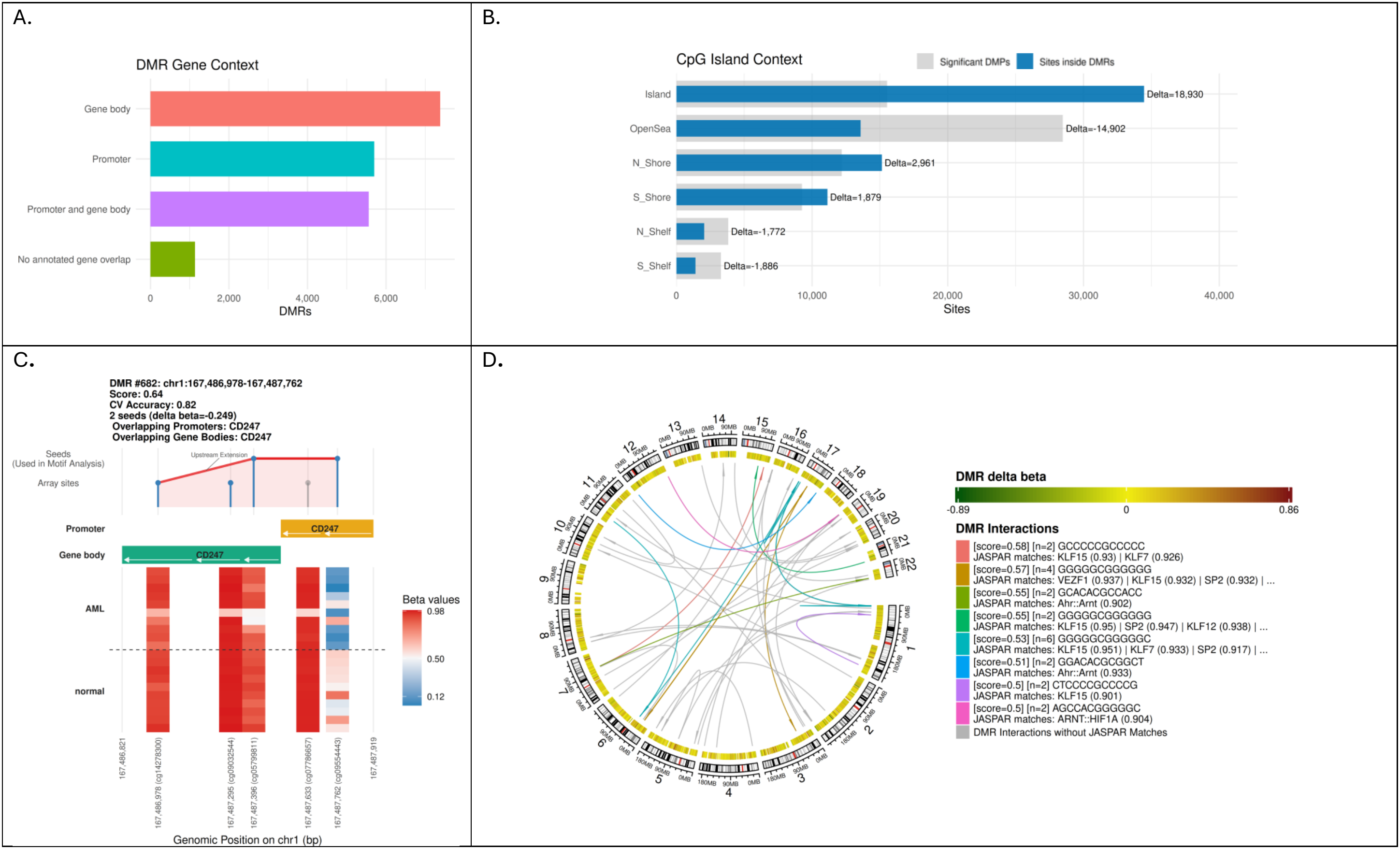
S-450K **CMEnt** DMR analysis and detection. The genomic annotations overlapped by DMRs (A) and the CpG island context of the sites inside DMRs, compared to the overall significant DMPs (B) are shown. Information about the top-scoring DMR based on predictive value is provided in panel C: a schematic related to the DMR formation; the gene context; and the underlying β values of 10 samples, selected out of each group using the k-nearest neighbors algorithm. In panel D, the identified DMR motif-based interactions (based on connected component analysis) are shown across the genome, with the ones whose average PWM matched an entry in the JASPAR database being also annotated with the corresponding transcription factor.

#### S-EPIC

Out of the 25,410 reported DMPs on the PDAC MethylationEPIC, 22,667 remained after preprocessing and probe filtering. The reanalysis study with **CMEnt** returned 2104 DMRs in less than 15 minutes, with a total coverage of 3.1 Mb and a median width of 1095.5 base pairs. All 29 DMRs reported by **Bumphunter** in the original publication overlapped with the results from **CMEnt**. 29.7% (6,739 probes) of the retained published DMPs were included in the DMRs assembled by **CMEnt**, in contrast to 1.0% (238 probes) from **Bumphunter**. The published DMPs had an overall small effect size with a median of approximately 0.09 for either direction (**Figure 3A**). The top-scoring DMR was located in the promoter region of CAMK2A and is hypermethylated (**Figure 3B**). More DMRs with a moderate effect size (>0.05) were found to be hypermethylated (590 overlapping with promoters and 371 with gene bodies) than hypomethylated (342 overlapping with promoters and 312 with gene bodies) **(Figure 3C**). Median widths of hypomethylated DMRs overlapping promoters or gene bodies were approximately twice those of hypermethylated DMRs, with significant differences according to Mood’s median test (**Figure 3C**). Comparisons of the two calling methods at the level of gene promoter enrichment analysis were performed using the **missMethyl** package^39^, with two GO terms and two pathways appearing in both promoter sets. The shared GO terms and pathways had higher FDR-adjusted p-values in the **CMEnt** analysis (**Figure 3D**). Visualization of the top enriched pathway, cadherin signaling, using **pathview**^40^ revealed a mixture of promoter hypermethylation and hypomethylation associated with cell-cell adhesion and junctional signaling (**Supplementary Figure 1**).

**Figure 3.**
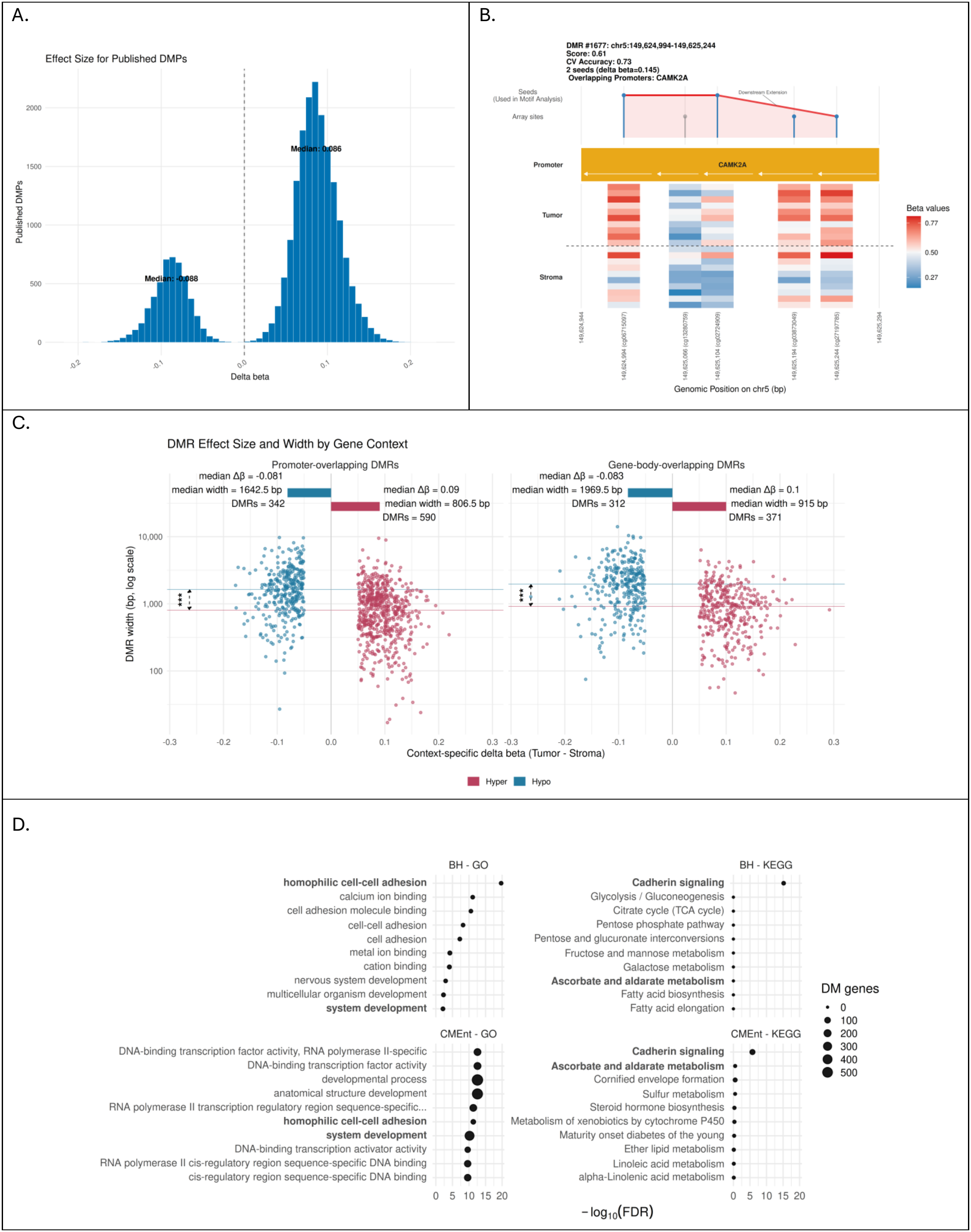
S-EPIC analysis-specific diagrams. A: Effect size histogram of the DMPs published in the original study ^37^. B: The top-scoring DMR based on predictive value. C: Scatter plot of the DMR width (log-scale) versus effect size, after filtering for |Δβ|>0.05, grouped by gene context, along with basic statistics and annotation about the significant difference between the effect size direction-stratified DMR width medians (***: p-value <0.001). D: Comparison of enriched GO terms and KEGG pathways reported from missMethyl for published Bumphunter (BH) and CMEnt results. Entries shared by both methods are shown in bold (bp: base pairs, DM: differentially methylated).

In the permutation assessment of this dataset, **CMEnt** exhibited a p-value of 0.001, namely none of the 999 null permutations assembled at least as many seeds as the observed analysis. The total base pair coverage (without considering covariates) was 3 Mb and 2,100 DMRs were recovered, values that dropped to a median of 386 kb and 513 DMRs respectively during the null permutations.

#### S-ONT

In the PNET case study**, DSS** produced a set of 8,541,242 seeds, of which 6,569,891 were retained after seed sparsification. **CMEnt** assembled 61,187 DMRs from this seed set in approximately 3 hours. Their median width was 2,704 bp, and 73.6% had Δβ < −0.05 (**Table 5**). The DMRs were spread across the genome, with a variable effect size (**Figure 4A**). The largest proportion of DMRs overlapped gene bodies (**Figure 4B**), while the DMR width and effect had a weak monotonic relationship for the top 1000 scoring DMRs (**Figure 4C**).

**Table 5.** S-ONT general statistics of the identified DMRs (bp: base pairs)

| **DMRs** | **Median width (bp)** | **Total coverage (bp)** | **Mean \|Δβ\|** | **Hypermethylated DMRs**<br>(Δβ>0.05) | **Hypomethylated DMRs**<br>(Δβ<-0.05) |
|---|---|---|---|---|---|
| 61187 | 2704 | 201541649 | 0.2776 | 14590 (23.8%) | 45062 (73.6%) |

**Figure 4.**
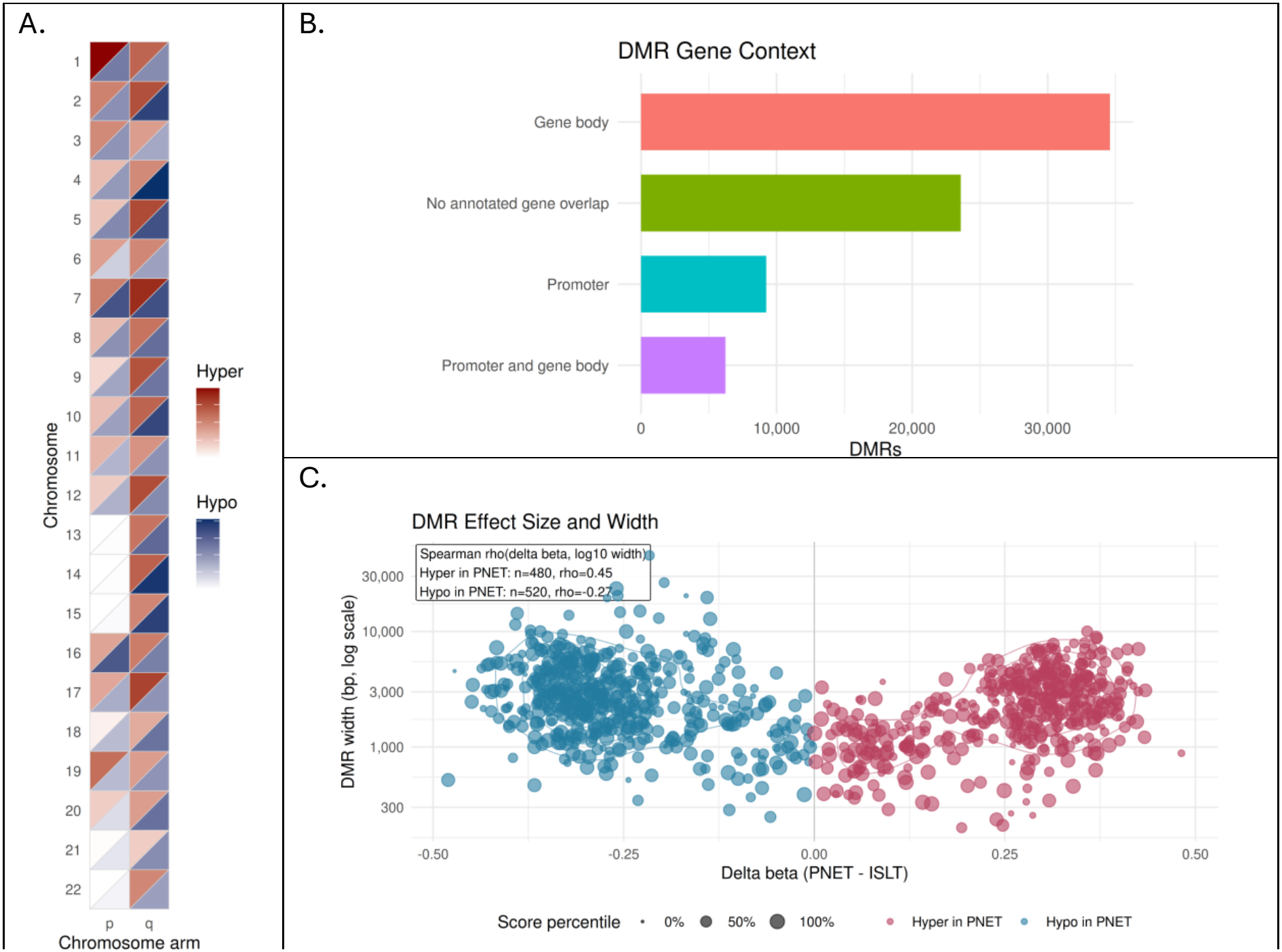
S-ONT analysis panel. A : Qualitative plot of the number of hypermethylated and hypomethylated DMRs within each chromosome arm. B: The density of genome-wide DMRs relative to gene context. C: The top 1000 scoring DMRs are shown on a semi-logarithmic scatter plot, based on their signed effect size (Δβ) and their width. (bp: base pairs, ISLT: islets, PNET: pancreatic neuroendocrine tumors).

## Data Availability

The package source code, installation instructions and documentation are available at https://github.com/CMG-UA/CMEnt (DOI: 10.5281/zenodo.22674678). The raw data for the generated in-house ONT dataset of 15 pancreatic neuroendocrine tumor (PNET) samples and 5 independent commercially acquired neuroendocrine islet samples are available upon request. The corresponding preprocessed methylation dataset and the data used in the remainder of the case studies and simulations are accessible at Zenodo (DOI: 10.5281/zenodo.20592943).

## Ethics/Consent statement

The in-house tissue human samples from which the long-read sequencing data used in this study originates were collected and processed in accordance with Good Clinical Practice guidelines and the Declaration of Helsinki. Under Article 20 of the Belgian Law of 19 December 2008 on the procurement and use of human bodily material for human application or scientific research, consent to an invasive procedure is deemed to include consent to the use of the collected bodily material for research. Accordingly, no additional consent was required for the use of these retrospectively collected samples. The study protocol and all subsequent amendments were approved by the UZA/UAntwerp Ethics Committee (Ref. No. 5074).

## Discussion

This work presents **CMEnt** as a complementary, seed-guided DMR regionalization framework that avoids explicit smoothing or segmentation while using local methylation connectivity to assemble DMP-supported regions. Because connectivity is estimated within groups, **CMEnt** may be applicable to unbalanced study designs, although its performance in strongly imbalanced cohorts requires further systematic evaluation. Retaining supporting seed identities also enables downstream motif analysis, which would otherwise be impossible within the context of a different framework. **CMEnt** achieved the highest mean DMR-level F1-score in B-450K and the highest mean base-pair F1-score and IoU in B-ONT. The B-ONT simulation highlights a key advantage of the entanglement-based strategy. In sparse or sequencing-derived methylation data, conservative model-based callers can achieve high precision by reporting only the most evident subset of regions, but this leaves a large fraction of the true regional signal undetected. **CMEnt**’s seed-driven approach maintained high macro-level precision while preserving sensitivity, and this translated into the highest base-pair recall, F1-score and IoU. Compared with **dmrseq**, the strongest sequencing-oriented comparator in this benchmark, **CMEnt** improved both macro-level recall and base-pair IoU while running substantially faster and with fewer overall required resources. **Hummingbird** was the fastest method, but its speed was associated with a considerable loss of recovered ground-truth coverage.

The benchmarks reported here should be interpreted with caution. Both simulation studies use **CMEnt**-associated simulation procedures, and the ONT benchmark additionally relies on synthetic sample augmentation from a small number of original samples. These simulations are useful for demonstrating that **CMEnt** can recover spatially coherent injected effects and operate across array- and sequencing-derived methylation formats, but they do not provide a fully independent assessment of superiority over existing DMR callers. That said, the computational resource benchmarks are faithful indicators of the performance and scalability of each tool, empowered by the multiple-iteration setting.

Through the first two case studies on methylation microarrays, the different perspectives produced novel insights compared to the original publications. **CMEnt**’s re-analysis of GSE63409 extends the Hu et al.^38^ study from a gene-level methylation and expression biomarker analysis into a region-level interpretation of AML-associated methylation architecture. Whereas the original publication integrated probe-level methylation and expression data to nominate AML-relevant pathways and prognostic genes, this work shows that the same methylation dataset contains a broad and spatially coherent regional signal, with CpGs retained inside **CMEnt** DMRs strongly enriched in CpG islands and shores, adding structure that was not explicit in the original gene-level methylation/expression analysis.

Re-analysis of GSE244696 with CMEnt preserves the main biological message of the original PDAC tumor-stroma study ^37^ while adding a regional view of the methylation signal. The **CMEnt** analysis confirms that the DMP signal in the original study is strongly compartmentalized, with many more tumor-hypermethylated than stroma-hypermethylated probes, but with clear methylation changes in both directions. **CMEnt** converts the published probe-level evidence into a much broader DMR landscape than the supplied **Bumphunter** regions. The richer representation allows for a better biological understanding, if we follow the general dogma of inverse relationship between promoter methylation and transcription. The cadherin signaling map, visualized with **pathview**, suggests compartment-specific epigenetic remodeling of adhesion-associated signaling in PDAC. Promoter hypomethylation of several cadherin/protocadherin and membrane-proximal components, together with promoter hypermethylation of selected catenin, Wnt-regulatory, desmosomal, and Hippo-associated genes, is consistent with altered cell-cell adhesion, junctional plasticity, cytoskeletal remodeling, and modified Wnt/Hippo mechanotransduction between tumor-enriched and stroma-enriched regions. This interpretation is biologically plausible in PDAC, where desmoplastic stroma, ECM stiffness, CAF activation, EMT-like plasticity, β-catenin signaling, and YAP/TAZ activity are tightly interconnected^41^. The two biological case studies are intended as demonstrations of interpretability rather than definitive mechanistic analyses. The spatial permutation analysis showed that regional assembly depended on the alignment between genomic position and methylation-profile structure.

The detailed analysis of the original in-house dataset in S-ONT was beyond the scope of this work, as it will be presented in a forthcoming publication. In the present study, we use it as a proof of concept to illustrate the ability of **CMEnt** to process large experimental ONT datasets across the genome. Indeed, the tool exhibited good scalability and filtered a large set of 8 million DMPs down to approximately 61 thousand DMRs, most of which were in functional regions.

**CMEnt** should be interpreted primarily as a seed-guided regionalization framework rather than as a fully de novo DMR discovery method. Its sensitivity is bounded by the quality, genomic density, and biological relevance of the supplied seed loci. Regions without significant or user-selected DMP support cannot be recovered. Conversely, false-positive or confounded seed loci can propagate into the regionalization step, particularly when local methylation correlation supports extension around these loci.

A second limitation concerns statistical inference. **CMEnt** combines seed-level p-values using Stouffer’s method and applies FDR correction, but these values should be regarded as region-level summaries of seed evidence rather than formal de novo region-level discovery p-values. A more rigorous inferential (and computationally demanding) framework would require an empirical null that repeats the complete workflow, directly estimating region-level false discovery rates while preserving the post-selection nature of the algorithm. As an example, the null permutation exercise of the S-EPIC case study took approximately 21 hours to complete 1000 runs.

The method also relies on reliable estimation of local methylation correlation. This is advantageous when neighboring CpGs share stable regulatory or chromatin context, but it may become unstable in small cohorts, highly heterogeneous tissues, strongly imbalanced designs, or settings with residual cell-composition effects. Therefore, **CMEnt** results should be interpreted alongside robust preprocessing, covariate modelling, and sensitivity analyses using alternative seed sets and entanglement settings.

Finally, the downstream ranking, block-detection, and motif-similarity modules should be considered exploratory. The SVM-based DMR score provides a useful prioritization measure, but cross-validated classification within small omics cohorts may be unstable and should not be interpreted as independent predictive validation. Likewise, motif-based grouping of DMRs may highlight recurrent sequence contexts among seed-supported regions, but the inferred “interactions” depend on assumptions about sequence similarity and require matched null models controlling for CpG density, GC content, region width, probe design, and genomic annotation. These modules are therefore best used for hypothesis generation, with validation in independent datasets or orthogonal molecular assays.

Overall, **CMEnt** is best viewed as a complementary framework for users who already trust their DMP analysis and want a transparent way to translate these loci into compact, interpretable DMRs across array- and sequencing-derived methylation data.

## Authors

- Mr. Vasileios Lemonidis^1,2,5^ is a PhD researcher working on the computational analysis of blood Liquid Biopsies of Neuroendocrine tumors. He holds a Master of Engineering in Electrical and Computer Engineering and a Master of Science in Bioinformatics. He has extensively worked with Machine Learning applications, both in academic and industrial settings.
- Prof. Dr. Ken Op de Beeck^1,2^ is an expert researcher and principal investigator of several projects related to epigenetic analysis and applying Machine Learning technologies in the discovery of novel biomarkers in numerous diseases.
- Prof. Dr. Joris Robert Vermeesch^4,5^ is the head of the Laboratory for Cytogenetics and Genome Research of KU Leuven, and an expert in Liquid biopsy and cfDNA sequencing methods, applied in non-invasive prenatal testing and cancer.
- Prof. Dr. Timon Vandamme^2,3^ is a medical expert in digestive oncology, specializing in Neuroendocrine tumors. He is a Clinical Senior Investigator at the Research Foundation – Flanders (FWO) with grant number 1803723N
- Prof. Dr. Guy Van Camp^1^ is the head of the oncogenetics and hearing loss research group at the Center of Medical Genetics, having extensive knowledge of Liquid Biopsies and designing novel Epigenetic analysis methods.
- Dr. Joe Ibrahim^1,2^ holds a PhD in Biomedical Sciences, with expertise in Bioinformatics and Epigenomics.

## References

1. Jones, P. A. Functions of DNA methylation: islands, start sites, gene bodies and beyond. Nature Reviews Genetics 2012 13:7 13, 484–492 (2012).

2. Baylin, S. B. & Jones, P. A. Epigenetic Determinants of Cancer. Cold Spring Harb. Perspect. Biol. 8, (2016).

3. Robinson, M. D. et al. Statistical methods for detecting differentially methylated loci and regions. Front. Genet. 5, 109926 (2014).

4. Jaffe, A. E. et al. Bump hunting to identify differentially methylated regions in epigenetic epidemiology studies. Int. J. Epidemiol. 41, 200–209 (2012).

5. Peters, T. J. et al. De novo identification of differentially methylated regions in the human genome. Epigenetics Chromatin 8, 6 (2015).

6. Pedersen, B. S., Schwartz, D. A., Yang, I. V. & Kechris, K. J. Comb-p: software for combining, analyzing, grouping and correcting spatially correlated P-values. Bioinformatics 28, 2986–2988 (2012).

7. Butcher, L. M. & Beck, S. Probe Lasso: A novel method to rope in differentially methylated regions with 450K DNA methylation data. Methods 72, 21 (2015).

8. Hebestreit, K., Dugas, M. & Klein, H. U. Detection of significantly differentially methylated regions in targeted bisulfite sequencing data. Bioinformatics 29, 1647–1653 (2013).

9. Lent, S. et al. Comparison of novel and existing methods for detecting differentially methylated regions. BMC Genetics 2018 19:1 19, 84-(2018).

10. Korthauer, K., Chakraborty, S., Benjamini, Y. & Irizarry, R. A. Detection and accurate false discovery rate control of differentially methylated regions from whole genome bisulfite sequencing. Biostatistics 20, 367 (2018).

11. Ji, T. A Bayesian Hidden Markov Model for Detecting Differentially Methylated Regions. Biometrics 75, 663–673 (2019).

12. Morris, T. J. et al. ChAMP: 450k Chip Analysis Methylation Pipeline. Bioinformatics 30, 428–430 (2014).

13. Mallik, S. et al. An evaluation of supervised methods for identifying differentially methylated regions in Illumina methylation arrays. Brief. Bioinform. 20, 2224–2235 (2019).

14. Sofer, T., Schifano, E. D., Hoppin, J. A., Hou, L. & Baccarelli, A. A. A-clustering: a novel method for the detection of co-regulated methylation regions, and regions associated with exposure. Bioinformatics 29, 2884 (2013).

15. Lawrence, M. et al. Software for Computing and Annotating Genomic Ranges. PLoS Comput. Biol. 9, (2013).

16. Wang, J., et al. BiocParallel: Bioconductor facilities for parallel evaluation. Preprint at 10.18129/B9.bioc.BiocParallel (2026).

17. Barrett, T., et al. data.table: Extension of data.framé. Preprint at 10.32614/CRAN.package.data.table (2026).

18. Hansen, K. D., Langmead, B. & Irizarry, R. A. BSmooth: from whole genome bisulfite sequencing reads to differentially methylated regions. Genome Biol. 13, R83 (2012).

19. Haider, S., Waggott, D. & C. Boutros, P. bedr: Genomic Region Processing using Tools Such as ‘BEDTools’, ‘BEDOPS’ and ‘Tabix’. Preprint at 10.32614/CRAN.package.bedr (2026).

20. Pagès, H. HDF5Array: HDF5 datasets as array-like objects in R. Preprint at 10.18129/B9.bioc.HDF5Array (2026).

21. Pagès, H., Aboyoun, P., Gentleman, R. & DebRoy, S. Biostrings: Efficient manipulation of biological strings. Preprint at 10.18129/B9.bioc.Biostrings (2026).

22. Pagès, H. BSgenome: Software infrastructure for efficient representation of full genomes and their SNPs. Preprint at 10.18129/B9.bioc.BSgenome (2026).

23. Tan, G. & Lenhard, B. TFBSTools: an R/Bioconductor package for transcription factor binding site analysis. Bioinformatics 32, 1555–1556 (2016).

24. Baranasic, D. JASPAR2024: Data package for JASPAR database (version 2024). Preprint at 10.18129/B9.bioc.JASPAR2024 (2024).

25. Wickham, H. Ggplot2: Elegant Graphics for Data Analysis. (Springer-Verlag New York, 2016).

26. Gu, Z., Eils, R. & Schlesner, M. Complex heatmaps reveal patterns and correlations in multidimensional genomic data. Bioinformatics 10.1093/bioinformatics/btw313 (2016) doi:10.1093/bioinformatics/btw313.

27. Gu, Z., Gu, L., Eils, R., Schlesner, M. & Brors, B. circlize implements and enhances circular visualization in R. Bioinformatics 30, 2811–2812 (2014).

28. Sievert, C. Interactive Web-Based Data Visualization with R, Plotly, and Shiny. (Chapman and Hall/CRC, 2020).

29. Chang, W., et al. shiny: Web Application Framework for R. Preprint at 10.32614/CRAN.package.shiny (2026).

30. Meyer, D., Dimitriadou, E., Hornik, K., Weingessel, A. & Leisch, F. e1071: Misc Functions of the Department of Statistics, Probability Theory Group (Formerly: E1071), TU Wien. Preprint at 10.32614/CRAN.package.e1071 (2025).

31. Lemonidis, V. RBedMethyl: Disk-backed Representation of ONT bedMethyl Files. Preprint at 10.18129/B9.bioc.RBedMethyl (2026).

32. Feng, H., Conneely, K. N. & Wu, H. A Bayesian hierarchical model to detect differentially methylated loci from single nucleotide resolution sequencing data. Nucleic Acids Res. 42, e69–e69 (2014).

33. Jung, N., Dai, B., Gentles, A. J., Majeti, R. & Feinberg, A. P. An LSC epigenetic signature is largely mutation independent and implicates the HOXA cluster in AML pathogenesis. Nature Communications 2015 6:1 6, 8489-(2015).

34. Aryee, M. J. et al. Minfi: A flexible and comprehensive Bioconductor package for the analysis of Infinium DNA Methylation microarrays. Bioinformatics 30, 1363–1369 (2014).

35. Benton, M. C. Illumina450K_filtering: A collection of resources to filter Illumina 450k and EPIC methylation arrays. Preprint at https://github.com/sirselim/illumina450k_filtering (2016).

36. Ritchie, M. E. et al. {limma} powers differential expression analyses for {RNA}-sequencing and microarray studies. Nucleic Acids Res. 43, e47 (2015).

37. Tomasich, E. et al. Immune cell distribution and DNA methylation signatures differ between tumor and stroma enriched compartment in pancreatic ductal adenocarcinoma. Translational Research 271, 40–51 (2024).

38. Hu, L. et al. DNA methylation-based prognostic biomarkers of acute myeloid leukemia patients. Ann. Transl. Med. 7, 737–737 (2019).

39. Phipson, B., Maksimovic, J. & Oshlack, A. missMethyl: an R package for analyzing data from Illumina’s HumanMethylation450 platform. Bioinformatics 32, 286–288 (2016).

40. Luo, W. & Brouwer, C. Pathview: An R/Bioconductor package for pathway-based data integration and visualization. Bioinformatics 29, 1830–1831 (2013).

41. Weniger, M., Honselmann, K. C. & Liss, A. S. The Extracellular Matrix and Pancreatic Cancer: A Complex Relationship. Cancers 2018, Vol. 10, Page 316 10, 316 (2018).

