## Supplementary 1 for "From DMPs to DMRs: CMEnt, Characterization of Methylation through positional ENTanglement"

### Supplementary 1: Algorithmic Details

1.1. DMR assembly

Let ${\{C_{i}\}}_{i\mathbb{\in N}}$ denote $N$ ordered studied cytosine sites included in the analysis along the genome, $S$ the set of samples, and $G$ the set of assessed groups. For a sample group $g\in G$, let $\boldsymbol{m}_{\boldsymbol{g,i}}\in\mathbb{R}^{s_{g}}$ be the centered vector of *logits* (i.e., M-values) of methylation values (i.e., beta values) at a specific position $C_{i}$, where $s_{g}$ is the number of samples in group $g$, $|S| :=\sum_{g} s_{g}$ and *logit* is the function $f(p) = log2(\frac{p}{1-p})$. For two consecutively studied sites $C_{k}$ and $C_{k+1}$, we define the within-group correlation:

$$\rho_{g}\left( k,k+1 \right):=corr\left( \boldsymbol{m}_{g,k},\boldsymbol{m}_{g,k+1} \right)=\frac{\boldsymbol{m}_{g,k} \cdot\boldsymbol{m}_{g,k+1}}{\left\| \boldsymbol{m}_{g,k} \right\|\left\| \boldsymbol{m}_{g,k+1} \right\|}$$

Let $a$ be a significance level and let $\hat{p}_{g\left( k,k+1 \right)}$ denote the p value associated with testing:

$$H_{0}:\rho_{g\left( k,k+1 \right)}=0$$

Let $d_{k,l}$ denote the coordinate-based distance of sites $k$ and $l.$ An *entangled* set is then defined as a maximal set of consecutive CpG sites $D=\{C_{j},C_{j+1},\ldots,C_{j+m}\}$, belonging to the same chromosome, such that, for all $k=j,\ldots,j+m-1$:

$$\hat{p}_{g\left( k,k+1 \right)}<a, d_{k,k+1}<d_{max}$$

where $d_{max}$ is a distance threshold. Under strong entanglement, the aforementioned conditions must hold for all sample groups $g$, and the significance level $\alpha$ is Bonferroni adjusted, to account for multiple testing. Under weak entanglement, which produces results more comparable to $\Delta\beta$-based algorithms, such as **DMRcate**, the condition must hold for at least one group. The binary output of dimension $N-1$ , describing the presence or absence of entanglement, stacked with the corresponding p-values, is denoted as a *connectivity* *array* (Pseudo-algorithm 1).

This formulation is the basis of the formation of a standardized population of DMRs, for a given methylation dataset and corresponding sample groups. $M$ selected methylated sites, which exhibit statistically significant differential methylation among the studied groups, are given as input seeds. The DMR computation is done by making the critical assumption that close, entangled seeds and surrounding locations belong to the same DMR. The proposed method is split into two stages (Pseudo-algorithm 2). To make the provided seeding points ( i.e., the DMPs ) cluster together, the first stage forms a seed-based *connectivity array*. At the second stage, the expansion step, the entirety of the sites is used to build a site-based *connectivity array*, and the DMRs from the previous stage are expanded in both directions, with the edge DMPs being compared to proximal CpGs. An additional permissive parameter can also be set at this stage, to join proximal neighbors i when the underlying $|\Delta\beta_{i}|:=|median_{j\in case}\left( \boldsymbol{\beta}_{ij} \right)-median_{j\in control}\left( \boldsymbol{\beta}_{ij} \right)|$ surpasses an explicitly set threshold . At the end, overlapping DMRs are merged. If p-values are provided for the seeds, Stouffer’s method is used on the raw p-values of the seeds contributing to the DMR formation, to generate a combined discovery statistic per DMR, which is then FDR-adjusted, producing the corresponding q-values.

By construction, the algorithm is independent of the experimental design, and therefore can be applied to any methylation assay, although it was initially intended for experiments on Illumina Microarrays. The algorithmic complexity, O($N^{2}S$), is primarily dictated by the input dimensions and numbers of seeds, as the algorithm operates directly on the methylation values, with the main overhead produced by the statistical significance testing operations. However, early-stopping conditions, intermediate DMR filtering prior to the expansion step, and a selection of significance testing methods (i.e., Monte-Carlo simulation for small groups, permutations for large groups, or parametric t-test under within-group normality and homoscedasticity assumptions) effectively reduce the number of computations.

| CONN_ARR($B$,$O$,$G$) 🡪 $C$: Connectivity Array Construction | | | |
| --- | --- | --- | --- |
|  | Parameters:  $p_{M}$🡨 0.05 # maximum p-value  $d_{M}$ 🡨 1e4 # maximum distance between connected sites  $z$ 🡨 1000 # chunk size  entanglement 🡨 “weak” # weak or strong | | |
|  | Input:  $B$ (MxN) 🡨 Methylation values sorted by genomic coordinates  $O$ 🡨 Corresponding genomic coordinates  $G$ 🡨 Samples Groups | | |
|  | Output:  $\boldsymbol{c}$ # connectivity array | | |
|  | $GI$ 🡨 column indices of B split by $G$ | | |
|  | $\boldsymbol{c}$ 🡨 FALSE vector of length nrow(B) – 1  $p_{limit}$ ← $p_{M}$ / \|$G$\| if strong, otherwise $p_{M}$ | | |
|  | $S$ 🡨 row indices of $B$ split into L chromosome-aware chunks, overlapping by 1 nucleotide base | | |
|  | $\boldsymbol{e}$ 🡨 row indices of $B$ corresponding to chromosomal ends | | |
|  | $\forall$ chunk $\boldsymbol{s}_{\boldsymbol{i}}$ in $S$ containing at least two sites: | | |
|  |  | n 🡨 length($\boldsymbol{s}_{\boldsymbol{i}}$) | |
|  |  | $\boldsymbol{k}$ 🡨 $\mathbf{s}_{\mathbf{i}}$[1:(n − 1)] | |
|  |  | $\boldsymbol{h}$ ← TRUE vector of length n − 1 if strong, otherwise FALSE | |
|  |  | $\forall$ g $\in\{G\}$: | |
|  |  |  | $GC$🡨 $logit$($B$[$\boldsymbol{s}_{\boldsymbol{i}}$, $GI$[g]]) # convert B group subset to M values |
|  |  |  | $CR$ 🡨 $GC$[1: ($n$-1),], $NX$🡨 $GC$[2:$n$,] |
|  |  |  | $\boldsymbol{p}$ 🡨 p-value from batch pairwise correlation significance testing of ($CR$, $NX$) |
|  |  |  | $\boldsymbol{significant}$ 🡨 $\boldsymbol{p}\leq p_{limit}$ |
|  |  |  | $\boldsymbol{h}$ ← $\boldsymbol{h}$ AND $\boldsymbol{significant}$ if strong, otherwise $\boldsymbol{h}$ OR $\boldsymbol{significant}$ |
|  |  | $\boldsymbol{c}$[$\boldsymbol{k}$] ← $\boldsymbol{h}$ AND (diff(O[$\boldsymbol{s}_{\boldsymbol{i}}$]) ≤ $d_{M}$) | |

Pseudo-algorithm 1 The construction of a sites connectivity array, in a simplified format. 2D variables are shown in UPPERCASE, vectors in **bold**. $logit$ represents the function $f(p) = log(p/(1-p))$ , $diff$ represents the consecutive coordinates differences, $concat$ represents row concatenation.

| CMEnt ($B,S$,$O,G$) 🡪 $D$ : **C**haracterization of **m**ethylation using positional **ent**anglement | |
| --- | --- |
|  | Input:  $B$ (MxN) 🡨 Beta values sorted by genomic coordinates  $\boldsymbol{s}$ 🡨 Seeds, indices of $B$  $O$ 🡨 $B$ genomic coordinates  $G$ 🡨 Samples Groups |
|  | Output:  $D$(Mx2), with columns: START,END |
|  | # **STAGE 1**: Connect seeds |
|  | SBETA 🡨 $B$[$\boldsymbol{s}$,] |
|  | $\boldsymbol{sc}$ 🡨 CONN_ARR(SBETA,$O$[$\boldsymbol{s}$],$G$) |
|  | $CC$ 🡨 connected components array of $\boldsymbol{s}$[$\boldsymbol{sc}$] # initial DMRs |
|  | # **STAGE 2**: Extend connections |
|  | $\boldsymbol{tc}$ 🡨 CONN_ARR($B$,$O$,$G$) |
|  | $EC$ 🡨 two-sided extension of $CC$ using $\boldsymbol{tc}$ # extended DMRs |
|  | $D$ 🡨 merging of overlapping intervals in $EC$ |

Pseudo-algorithm 2 The logical steps comprising CMEnt. 2D variables are shown in UPPERCASE, vectors in **bold**.

1.2. DMR Ranking

Once DMRs have been assembled, a ranking process is applied to measure the predictive value of the assembled regions. The support vector machine, with a radial basis function (RBF) kernel, a machine learning model implemented in the R package **e1071**, is used to perform stratified 5-fold cross-predictions on each identified DMR. At this stage, the sample groups are collapsed to binary labels, in a case-control framework. In a mathematical context, let $\boldsymbol{l}:\boldsymbol{g}=c, c\in G$be the binary labels. For each DMR, an RBF-kernel SVM was fitted to M-values at its supporting sites using stratified five-fold cross-validation. Each model was trained on four folds and evaluated on the remaining fold, yielding one held-out decision value per sample. The produced decision values $\boldsymbol{v}_{\boldsymbol{d}}$ , namely the distance of each prediction from the SVM RBF transformed hyperplane, were then used to make a margin-sensitive score $y$ for each DMR, constructed by the exponential of the negative mean logistic loss:

$$y:=\exp\left( -E\left[ \boldsymbol{L}_{\boldsymbol{s}} \right] \right), L_{s_{i}}:= \log\left( 1+\exp\left( -y_{i} v_{d_{i}} \right) \right), i\in S$$

with the signed decision values in place of probabilities and where $y_{i}$denotes the mapping from binary to signed labels {0:-1,1:1}. The produced scores were finally used to rank the DMRs based on the potential they have in the prediction task of identifying the case group.

1.3. DMR Block Formation

DMR ranking scores exhibit a spatial relationship, in response to the evolutionary nature of methylation aberration among the studied samples, with blocks, i.e. regions containing multiple DMRs, produced by such expansion events. We developed an algorithm to capture such events. We first apply an adaptive Gaussian smoothing step on the scores $\boldsymbol{y}$ of the identified set of DMRs, let $D$, with midpoints $\boldsymbol{x}$, to account for unequal spacing between proximal DMRs, deriving the kernel from the $k=5$nearest neighbors:

$$\hat{y_{i}}:=\frac{\sum_{j} y_{j} w_{j}}{\sum_{j} w_{j}}, w_{j}:=\exp\left( -\frac{d_{j}^{2}}{{2d_{j}}_{max}^{2}} \right), j=argmin_{J\subset D,\left| J \right|=k}\sum_{j\in J} d\left( x, x_{j} \right)$$

We subsequently apply the Pruned Exact Linear Time (PELT) change-point detection algorithm^1^ to obtain piecewise-linear segments of the smoothed DMR scores. Candidate blocks comprise a rising segment followed by optional near-flat segments and a falling segment, with slope thresholds determined by the chromosome-specific median absolute deviation of segment slopes. Candidates are split at excessive genomic gaps, and only portions retaining the rising-to-falling pattern are kept.

*1.4. DMR Motif-based Interaction Analysis*

The nature of the proposed algorithm, to be based on positional entanglement, can be exploited to produce a sequence motif per DMR, by extracting the flanking sequences of each seed that supported its construction. Under the assumption that locations with similar sequences are accessible by similar enzymes, DMRs with similar motifs around their supporting seeds are potential substrate candidates of known enzymes, whose action is dysregulated in the presence of disease. Under this premise, the position weight matrix (PWM) is computed for each DMR seed group. For methylation-array data, the PWMs are also adjusted by the PWM constructed by considering all possible indexed locations, to account for platform selection biases. After removing the two central positions, which always include a C most likely followed by a G, and centering base frequencies around 0.25, the cosine similarity matrix of the collapsed PWMs is formed. Then, proximal DMRs with similar motifs are grouped together, based on connected component analysis. The average PWM per grouping (component) is calculated, and compared with entries in the JASPAR database, along with its reverse complement. The exercise of identifying JASPAR matches is also enabled at the level of individual DMRs, with the anticipated reduction in biological power.

1.5 DMR simulation

**CMEnt** implements an auxiliary function for DMR simulation, to create datasets with available ground truth, for benchmarking purposes, inspired by the **DMRseq** simDMRs function, extending it to include spatial correlation. All inputs are first represented as methylated counts $\boldsymbol{M}$ and coverage counts $\boldsymbol{C}$, with beta values estimated as $\frac{\boldsymbol{M} + 0.5}{\boldsymbol{C} + 1}$, using Jeffreys-style pseudo-counts. Beta-value matrices without coverage information, such as microarray data, are converted to pseudo-counts with fixed coverage 100. If covariates are supplied, their linear effects are removed on the logit methylation scale while preserving each site's mean signal. Candidate regions are contiguous genomic site segments; adjacent sites remain in the same segment when they are on the same chromosome and no more than $g_{m}$(:=500) bp apart. Eligible segments contained 5–500 CpG sites in B-450K and 50–2,000 CpG sites in B-ONT. Segment sampling is weighted toward regions whose median methylation is near 0.5, reducing floor and ceiling effects. For each selected DMR, a smooth regional effect profile is evaluated over the selected positions after expanding the segment by a flank fraction $r_{f}$(:=0.2) on both sides. With center $c$, expanded width $W$, and $d$(:=4) the tri-weight profile degree, the site weight is:

$$w_{i}:=\left( 1 - min\left( \frac{2\left| pos_{i} - c \right|}{W} , 1 \right)^{d} \right)^{d}$$

$\Delta\beta_{\max}$, the maximum absolute methylation difference observed, randomly sampled in the simulation experiments, is perturbed per DMR, by adding a random effect-size beta-distributed jitter of 0.1 (inspired by **DMRseq** simDMRs) to it. A signed maximum effect is then drawn as $a_{i}:=s\cdot\Delta\beta_{\max}\cdot w_{i}$, where $s:\{-1,1\}$ is chosen as hyper- or hypo-methylating and is flipped when needed to avoid the beta-scale boundary. Case-sample probabilities are shifted through the logit scale; for baseline probability $p_{i}$ , estimated by the underlying methylation value logit, and correlated site-level noise $e_{i}$ , the simulated case probability is:

$${p_{s}}_{i}:=plogis(qlogis\left( p_{i} \right) + qlogis\left( clamp\left( p_{i} + a_{i} \right) \right) - qlogis(p_{i}) + e_{i})$$

where $plogis\left( \right)$ and $qlogis\left( \right)$ are the cumulative distribution function and quantile function of the logistic distribution respectively, and $clamp\left( \right)$restricts the contained quantity within 0 and 1. The noise term $e_{i}$ is generated by smoothing independent normal variates across neighboring sites defined by a neighboring window of 5 CpG sites. Its standard deviation is calibrated from a small lookup table so that the induced adjacent-site correlation approaches the larger of expected correlation $c_{e}$(:=0.7) and the fitted local background correlation. Finally, methylated counts at affected sites are regenerated from the shifted probabilities and original coverage, drawn from a binomial distribution, with size parameter $\boldsymbol{C}$ and probability $\boldsymbol{p}_{\boldsymbol{s}}$ .

1.6 NGS dataset augmentation

**CMEnt** also implements augmentBSSeq, a function that, given a number of (healthy control) samples, generates a number of synthetic instances, while preserving both per-site coverage and methylation marginals and the local correlation structure of neighboring sites. Coverage and methylation are first fitted with per-site Poisson and Beta distribution marginals respectively, then synthetic samples are drawn through chromosome-local Gaussian copula fields $\mathcal{F}$ whose dependence is estimated from adjacent sites in the observed data. Local correlation is represented by an exponential Gaussian copula. For adjacent sites separated by gap $g$, estimated by the intra-chromosomal median, and length scale $s_{l}$ estimated for coverage from adjacent-site correlations of $log1p\left( \boldsymbol{C} \right)$ and for methylation from adjacent-site correlations of $qlogis\left( p_{ij} \right)$, the latent correlation is defined as $\varphi:=e^{-\frac{g}{s_{l}}}$ . The chromosome-local field is then defined as:

$$\mathcal{F}_{i} = \varphi_{i} * \mathcal{F}_{i-1} + \sqrt{1 - \varphi_{i}^{2}} * \varepsilon_{i}$$

with $\varepsilon_{i}$ sampled from a standard Gaussian distribution.

For coverage, each site $i$ receives a Poisson mean $\lambda_{i}=E\left( C_{ij} | C_{ij}>0 \right)$. The coverage Gaussian field $\mathcal{F}^{\boldsymbol{C}}$ is transformed into uniform variates by using the standard normal CDF $U_{i}:=\Phi(\mathcal{F}_{i}^{\boldsymbol{C}})$. These variates are clipped to [ε,1-ε], where ε=10^-10^, and converted into coverage counts using the Poisson quantile function $qpois\left( U_{i}, \lambda_{i} \right)$. The resulting counts are bounded below by one. A similar process, applied to a Beta distribution, is used to augment the methylation signal, using the method of moments; covered observations are estimated as $\boldsymbol{P}=\frac{\boldsymbol{M} + 0.5}{\boldsymbol{C} + 1}$, using Jeffreys-style pseudo-counts. The site mean $\mu_{i}:=E[\boldsymbol{p}_{i}]$ is estimated and the across-sample variance $Var(\boldsymbol{p}_{\boldsymbol{i}})$ is converted to a Beta concentration $\kappa_{i}=\frac{\mu_{i}\left( 1-\mu_{i} \right)}{Var\left( \boldsymbol{p}_{\boldsymbol{i}} \right)}-1$ . Site concentrations are shrunk toward an empirical prior $\kappa_{p}$. The prior concentration $\kappa_{p}$ is the larger of 12 and the median of the finite site-specific concentration estimates among sites with positive coverage in at least three original samples. If this median is not finite, $\kappa_{p}$ is set to 20. Site concentrations are then shrunk toward$\kappa_{p}$ using the sample-size-dependent weight $w_{i}$ ($w_{i}:=\frac{max\left( n_{i}- 1, 0 \right)}{max\left( n_{i}- 1, 0 \right) + 4}, n_{i}=\sum_{j} 1(C_{ij}>0)$) , so that the final site concentrations are $\tilde{\kappa_{i}}=w_{i}\kappa_{i}+\left( 1-w_{i} \right)\kappa_{p}$. Missing concentration estimates receive the prior directly, and final concentrations are bounded to [4, 500]. The Beta distribution coefficients are estimated by the shrunk concentrations as $\alpha=E\left[ \boldsymbol{p}_{i} \right]\tilde{\kappa_{i}}$ and $\beta=(1-E\left[ \boldsymbol{p}_{i} \right])\tilde{\kappa_{i}}$. The methylated and unmethylated counts are estimated by a Binomial sampling step, whose success probability is the methylation proportion sampled from the site-specific Beta distribution.

The initial length scales are refined by bisection against the observed median adjacent-site correlation after passing simulated latent pairs through the same Poisson, Beta, and Binomial sampling layers used for final augmentation. This compensates for correlation attenuation caused by the marginal sampling steps.

### References

1.	Killick, R., Fearnhead, P. & Eckley, I. A. Optimal detection of changepoints with a linear computational cost. *J. Am. Stat. Assoc.* **107**, 1590–1598 (2012).
