## Supplementary 2 for "From DMPs to DMRs: CMEnt, Characterization of Methylation through positional ENTanglement"

Supplementary 2: Experimental Details

The data used for the following experiments are available at [10.5281/zenodo.20592943](https://doi.org/10.5281/zenodo.20592943)

**1. B-450K**

The input parameters for **CMEnt**’s simulateDMRs function were num_dmrs: 500, min_sites: 5, max_sites: 500, min_dmr_size: 50, max_dmr_size: 2000 and delta_jitter: 0.1, while random seed, expected_corr and delta_max0 were randomly selected from the range {0..1000}, [0.3, 0.7] and [0.2, 0.5] respectively. Age and predicted gender covariates were additionally considered during simulation. **Bumphunter**’s (maxGap:2000, nullMethod: ”bootstrap”, bh:100) cutoff parameter was tuned using iterative approximation, and the results were filtered using bh_region_p < 0.05. **DMRcate** was run with fdr:0.05, lambda:1000 , min.cpgs:3, and betacutoff:0.05. **ProbeLasso** is implemented within the **ChAMP** suite, and was executed with adjPvalDMR: 0.05, adjPvalProbe:0.1, meanLassoRadius: 500, minDmrSep: 500 and minDmrSize: 50. **comb-p** was executed with dist: 500, region_filter_p: 0.01, and a subsequent filtering of the results, keeping DMRs with z_sidak_p$\leq$0.05 and n_probes$\geq$3. DMPs were identified using CMEnt's findDMPsArray helper function, and sites with an FDR-adjusted p-value below 0.05 were selected as seeds. **CMEnt** buildDMRs was run with max_bridge_seeds_gaps: 0, max_bridge_extension_gaps: 1, min_seeds: 2, min_sites: 3, ext_site_delta_beta: 0.1 and expansion_window: 2000.

**2. B-ONT**

**CMEnt** simulateDMRs function was run with parameters num_dmrs: 1000, min_sites: 50, max_sites: 2000, min_dmr_size: 500, max_dmr_size: 5000 and delta_jitter: 0.1, while seed, expected_corr and delta_max0 were randomly selected from the range {0..1000}, [0.3, 0.7] and [0.2, 0.5] respectively. DMPs were identified using **DSS**, and sites with an FDR-adjusted p-value below 0.05 were selected as seeds. The ground truth was used to assess the tool versus **DMRcate**, **DMRseq, DSS** and **hummingbird**. **DMRcate** was run with fdr: 0.05, lambda: 1000, min.cpgs: 50, and betacutoff: 0.05. **DMRseq** was executed with cutoff: 0.1 and minNumRegion: 50. **DSS’s** DMLtest function was executed with smoothing: TRUE and smoothing.span: 500, followed by callDMR with parameters p.threshold: 1e-5 and minCG: 50.  **hummingbird** input parameters were min_sites: 50 and max_gap: 300. **DMRseq** and **DMRcate** were run using chunk-based operations, with chunks of 500,000 bp and flanking overlaps of 2,000 bp, to remain within the available memory. CMEnt was run with the following command:

```
CMEnt::buildDMRs(
    beta = beta,
    seeds = seeds,
    pheno = pheno,
    seeds_id_col = "site_id",
    sample_group_col = "Sample_Group",
    genome = "hg38",
    entanglement = "weak",
    testing_mode = "parametric",
    max_bridge_seeds_gaps = 1,
    max_bridge_extension_gaps = 2,
    min_seeds = 2,
    min_sites = 25,
    max_pval = 0.05,
    ext_site_delta_beta = 0.1,
    max_lookup_dist = 1000
)
```

**3. S-450K**

For S-450K, the dataset and sample sheet were extracted from GEO with accession number GSE63409. As confounders to control for, the predicted sex (predictedSex), the individual ID (subject.id.ch1), and the cell type (source_name_ch1) were considered.

**CMEnt**’s findDMPsArray helper function was used to extract the DMPs using **limma**:

```
dmps <- CMEnt::findDMPsArray(
    beta,
    pheno,
    sample_group_col = "subject.status.ch1",
    id_col = "V1",
    covariates = c("predictedSex", "subject.id.ch1", "source_name_ch1"),
    array = "450K",
    genome = "hg19"
)
```

Seeds were selected using a Benjamini-Hochberg-adjusted p-value below 0.05 and |Δβ| ≥ 0.05. Then, the DMRs were assembled with:

```
dmrs_cment <- CMEnt::buildDMRs(
    beta = beta,
    seeds = seeds,
    pheno = pheno,
    sample_group_col = "subject.status.ch1",
    testing_mode  = "parametric",
    covariates = c("predictedSex", "subject.id.ch1", "source_name_ch1"),
    max_bridge_seeds_gaps  = 1,
    max_bridge_extension_gaps = 3,
    min_seeds = 2,
    min_sites = 3,
    ext_site_delta_beta = 0.2,
    max_lookup_dist = 1000,
    max_pval = 0.05,
    entanglement = "weak"
)
```

**4. S-EPIC**

In the S-EPIC study, all the reported DMPs from the original publication “Suppl_Table 1” supplementary table were used as seeds. From the GSE244696 sample sheet, the “predictedSex” column was used as a covariate and “tissue.ch1” column was used as the sample-group column. The command used to build the DMRs is shown below:

```
dmrs_cment <- CMEnt::buildDMRs(
    beta = beta,
    seeds = dmps,
    pheno = pheno,
    testing_mode  = "parametric",
    seeds_id_col = "site_id",
    sample_group_col = "tissue.ch1",
    covariates = "predictedSex",
    max_bridge_seeds_gaps = 1,
    max_bridge_extension_gaps = 3,
    min_seeds = 2,
    min_sites = 3,
    ext_site_delta_beta = 0.2,
    max_lookup_dist = 1000,
    max_pval = 0.05,
    entanglement = "weak"
)
```

**5. S-ONT**

In the S-ONT study, the auxiliary CMEnt function findDMPsBSSeq was used with the following arguments:

```
dmps <- CMEnt::findDMPsBSSeq(
    bsseq_object,
    samplesheet = pheno,
    sample_group_col = "Sample_Group",
    id_col = "Sample_ID",
    case_group = "PNET"
)
```

Sites with a Benjamini-Hochberg-adjusted p-value below 0.05 were selected as seeds, followed by sparsification using sparsifySeeds with min_distance = 50 bp. Subsequently, buildDMRs was run with the following inputs:

```
dmrs_cment <- CMEnt::buildDMRs(
    bsseq_object,
    sparsified_seeds,
    pheno,
    genome = "hg38",
    sample_group_col = "Sample_Group",
    entanglement = "weak",
    testing_mode = "parametric",
    expansion_window = 10000,
    min_seeds = 2,
    min_sites = 50,
    max_pval = 0.05,
    ext_site_delta_beta = 0.1,
    max_lookup_dist = 1000
)
```
