## Supplementary Figure 1 for "From DMPs to DMRs: CMEnt, Characterization of Methylation through positional ENTanglement"

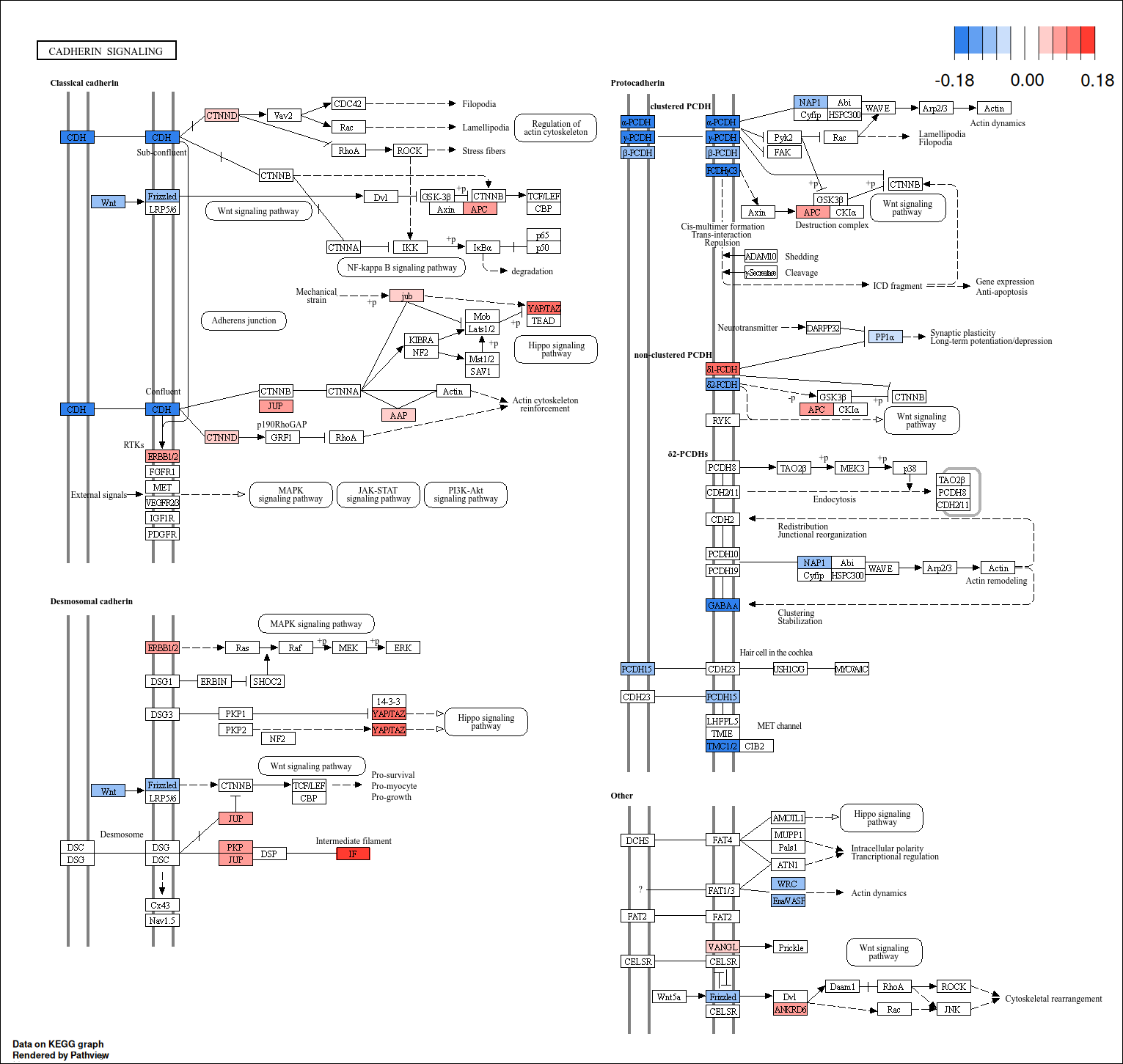

**Supplementary** **Figure 1**. Cadherin signaling pathway in S-EPIC, colored by promoter methylation differences between tumor and stroma. Red indicates higher promoter methylation in tumor, and blue indicates lower promoter methylation in tumor. The pathway was visualized using **pathview**.
